# TinkerBee: an agentic metabolic model builder as a foundation for autonomous scientific reasoning

**DOI:** 10.64898/2026.12.22.776212

**Authors:** Haixing Piao, Patrick F. Suthers, Sri Harsha Adusumilli, Brian F. Pfleger, Costas D. Maranas

**Affiliations:** Department of Chemical Engineering, The Pennsylvania State University, University Park, PA 16802, USA; Department of Chemical and Biological Engineering, University of Wisconsin–Madison, Madison, WI 53706, USA; DOE Center for Advanced Bioenergy and Bioproducts Innovation, University of Illinois Urbana–Champaign, Urbana, IL, 61801, USA; DOE Great Lakes Bioenergy Research Center, University of Wisconsin–Madison, Madison, Wisconsin, USA

**Keywords:** Agentic Framework, Genome Scale Metabolic Model, Yarrowia lipolytica

## Abstract

Understanding biological systems requires explaining how individual molecular mechanisms collectively elicit observed phenotypes. Unlike mathematics, where formal verification enables artificial intelligence (AI) reasoning, biology lacks widely available mathematically structured representations of accumulated scientific knowledge. Here we introduce TinkerBee, an agentic system that autonomously reconstructs species-specific metabolic models and uses them to direct scientific discovery. TinkerBee extracted 632,794 standardized scientific facts from 4,149 publications for the specialty yeast *Yarrowia lipolytica*. Following knowledge atomization, TinkerBee autonomously reconstructed a strain-specific genome-scale metabolic model (iYlBee). iYlBee achieved a standardized model quality score (MEMOTE) of 87.8%, representing a 78.1% improvement over the expert-curated *Y. lipolytica* model and a 26.3% improvement over the Saccharomyces cerevisiae consensus model developed after more than two decades of effort. iYlBee achieved complete reaction mass balance, no thermodynamically infeasible cycles and 94.2% agreement with growth phenotypes across 207 carbon sources. TinkerBee revealed over 2,000 mechanistic gaps, formulated testable hypotheses and designed experiments, evaluating anticipated outcomes through explicit model modifications. Alternative mitochondrial and peroxisomal pathways for L-isoleucine degradation were proposed and subsequently confirmed by experiment. TinkerBee achieves metabolic model building through autonomous scientific reasoning in support of biological discovery and design of future experiments.

## Introduction

Mechanistic understanding in biology links molecular processes to cellular behavior, explaining how regulatory interactions coordinate pathway activities, how genetic perturbations redistribute metabolic fluxes, and how biochemical constraints shape cellular phenotypes. Mechanistic understanding encoded into metabolic models can help link findings across experimental conditions, enable predictions for unknown phenotypes, and suggest interventions to improve bioproduction^1-3^. Recent advances in biological agentic artificial intelligence (AI) systems including Co-Scientist^4^, The AI Scientist-v2^5^, Robin^6^, Biomni^7^ and Kosmos^8^ demonstrated an ability to formulate hypothesis, conduct analyses, and report findings autonomously. Even though such AI systems were successful in elucidating novel connections^9^, the mechanistic undergirding behind these discoveries, remained elusive. To date, the applications of agentic AI in scientific research has predominantly prioritized structure prediction^10^, parameter value inference^11^, and automated task execution^12^ over mechanistic understanding. This posture may hinder progress in biology where linking new discoveries with established mechanistic understanding is paramount^13,14^.

In biochemistry and microbiology, genome-scale metabolic (GSM) models integrate accumulated mechanistic knowledge into mathematical representations of organism-specific cellular metabolism^15^. These models have guided interpretation of experimental observations^16^, identification of gene functions^17^, determination of essential genes as drug targets for pathogen^18^, prediction of metabolic phenotypes^19^, and the engineering of microorganisms for biochemical production^20^. GSM models offer a mathematically rigorous way of reconciling experimental observations such as growth rate and nutrient utilization with biological imperatives such as mass and charge conservation. Discrepancies between model predictions and experimental observations can expose missing biochemical reactions, unidentified enzyme functions or incorrect assumptions about cellular metabolism^2^. Resolving these discrepancies requires examining evidence, proposing candidate mechanisms, testing their network-level consequences and designing experiments to resolve among them. GSM models therefore both encode established knowledge and help reveal what remains unknown.

However, GSM model reconstruction is labor-intensive requiring extensive literature review, reaction identification, gene assignment, compartmentalization, and verification of biochemical consistency. Automated reconstruction tools, such as RAVEN^21^ and CarveMe^22^, have reduced the effort required but rely on predefined biochemical databases (*e*.*g*., KEGG^23^ and UniProt^24^) and reference metabolic BiGG^25^ models. Consequently, extensive manual curation remains necessary to integrate organism-specific evidence from primary scientific literature, resolve network gaps, and establish biological consistency. Although recent machine learning approaches have facilitated specific curation tasks, such as gene annotation and the automated reconstruction of functional, evidence-supported GSM model construction remains resource-intensive^26^. More ominously, the pace of GSM reconstruction is falling behind genome-sequencing^27^. New studies, omics data and reassessed literature continually prompt revisions to existing models^28^, resulting in multiple model versions. GSM model reconstruction therefore provides both a pressing need and a demanding test for agentic AI to integrate, verify, and extend accumulated mechanistic knowledge.

Here we introduce TinkerBee, an agentic AI framework that transforms fragmented scientific knowledge into computationally testable mechanistic representations of biological systems and uses inconsistencies thereof to direct scientific investigation. We demonstrate TinkerBee through the generation of a GSM model for *Yarrowia lipolytica* W29, an industrially relevant oleaginous yeast for lipid production^29^. TinkerBee extracted 632,794 scientific facts with experimental context and source provenance from 4,149 publications. Using locally deployed AI models, TinkerBee reconstructed and curated iYlBee in approximately 56 hours using two NVIDIA A100 GPU (total of 80 GB of VRAM).

Treating biochemical databases and scientific literature as evidence rather than the ground truth, TinkerBee reconciles ingested information through the mechanistic framework encoded by the GSM model. Because every reaction, cofactor and cellular compartment must inter-operate with the rest of the metabolic network, TinkerBee reveals both omissions and inconsistencies such as erroneous reaction compartment assignments or wrong cofactor specificities, and uncovers functional relationships not recognized in the corpus of ingested data. TinkerBee investigates discrepancies between predictions and observations, evaluates alternative mechanisms and designs experiments that can be run by autonomous platforms such as iBioFoundry^30^. Its modest computational requirements (80 GB of VRAM) and open knowledge base enable independent laboratories to reproduce and extend its models. Whereas data-driven virtual cells predict how cells will behave^31^, TinkerBee lays the foundation for explaining the cellular machinery recruited for explaining observed phenotypes.

## Methods

TinkerBee consists of five stages: (1) Context-aware Agents (CABee), (2) ModelBee, (3) model curation (BeeWise), (4) BeeTective, and (5) BeeCurious (Fig. 1). CABee finds and atomizes scientific literature, including text, figures, and supplemental or linked data, into tabulated data and structured biological and methods information using the ASD-STE100 Simplified Technical English standard^32^ and Systems Biology Ontologies^33^. It excludes nonnarrative components as well as of conjecture and speculation within the narrative components. CABee is independent of scientific inquiry and can accommodate different domain specific ontologies. Downstream agents operate exclusively on the atomized corpus of scientific facts and experimental methods, preserving evidence provenance, facilitating reproducibility, and allowing individual sources to be reassessed or excluded.

**Figure 1.**
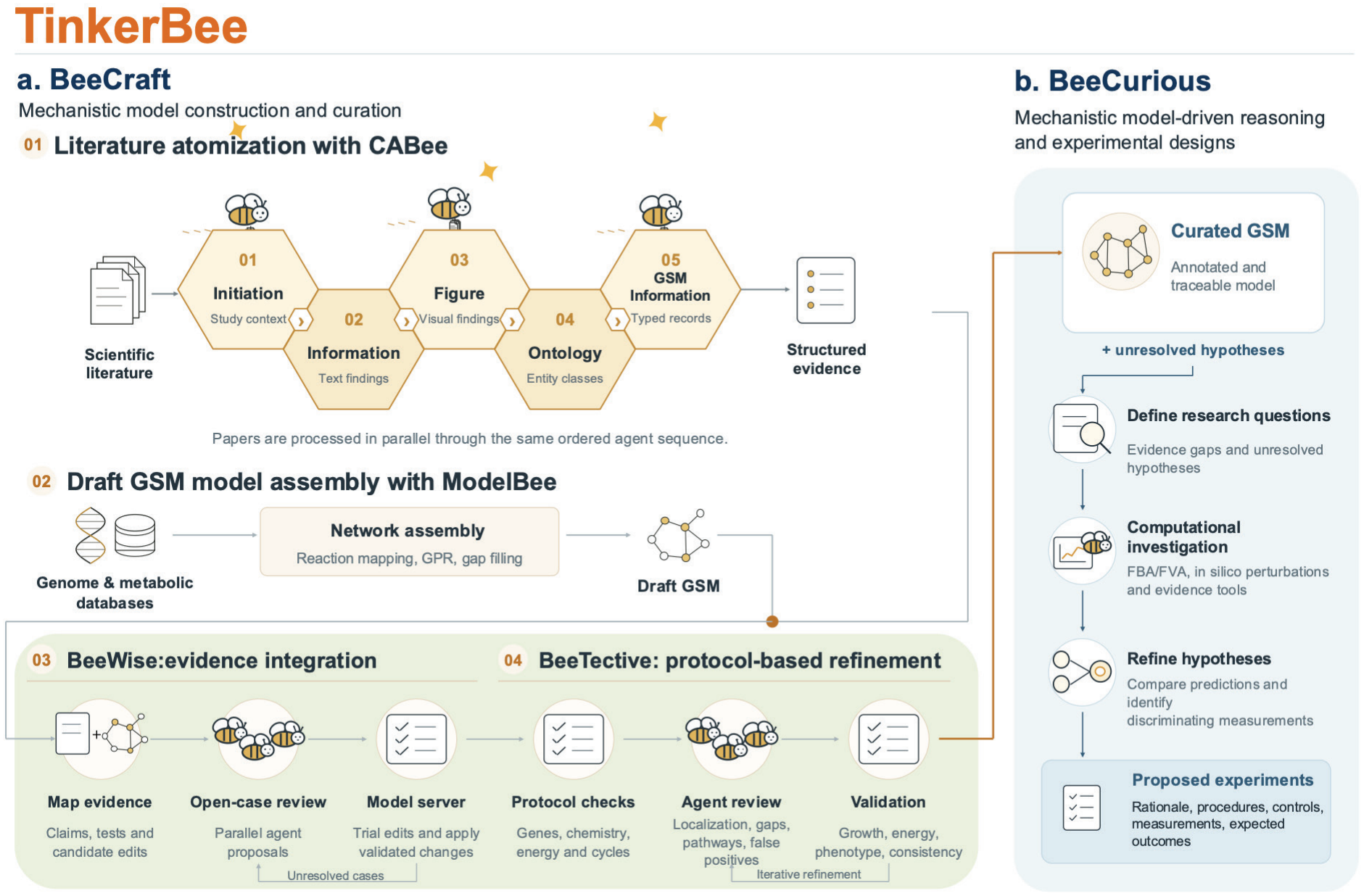
Overview of the TinkerBee workflow specialized for automated reconstruction and curation of genome-scale metabolic models. The context-aware agent (CABee) using the Qwen 3.8 27B model extracts and organizes organism-specific biological evidence from scientific publications, including text, figures, and supplementary materials. In parallel, a draft GSM model is reconstructed from genomic and metabolic databases using deterministic algorithms. The extracted evidence is integrated into the draft GSM model, and unresolved metabolic inconsistencies are identified for agentic curation. Agents propose model modifications, including reaction additions, gene assignments, compartment corrections, and gap resolution. Each proposed modification undergoes deterministic validation to ensure metabolic consistency, growth feasibility, and energy balance. This iterative process generates a curated GSM model with traceable biological evidence and improved model quality that can be used to generate new hypothesis.

In parallel, the specialized component ModelBee constructs the target deterministic model. It obtains the relevant genome and reconstructs a draft GSM model using KEGG^23^, UniProt^24^, MetaNetX^34^, and ChEBI^35^. Reaction directionality is constrained using Gibbs free energy estimates by dGPredictor^36^. Deterministic gap-filling algorithms enable biomass production under the specified growth conditions without introducing first-law thermodynamically infeasible energy-generating cycles. BeeWise then begins the model curation stages by integrating the biological records extracted by CABee into the draft GSM model. TinkerBee uses AI agents to investigate unresolved metabolic mechanisms and propose model modifications through a Model Context Protocol (MCP) server. Rather than allowing agents to directly edit the model, the server implements and evaluates proposed modifications using COBRApy^37^, flux balance analysis^38^, and predefined biological and physicochemical constraints.

BeeTective iteratively applies GSM model refinement following the reconstruction protocol of Thiele and Palsson^15^. It investigates metabolic gaps, blocked reactions, gene assignments, reaction localization, and discrepancies between predicted and observed phenotypes. Model modifications without direct biological evidence are recorded as hypotheses rather than established biological functions. Finally, module BeeCurious uses the curated model, extracted scientific evidence, and available computational tools to investigate unresolved hypotheses and refine research questions. BeeCurious proposes experiments within predefined constraints, including available equipment, resources and experimental duration. Each proposal specifies objectives, hypotheses, step-by-step procedures, controls, measurements and expected outcomes. See Supplementary Methods for technical details and case-specific implementations.

## Experimental Methods

### Yarrowia lipolytica growth experiments

A single colony of *Yarrowia lipolytica* W29 from a freshly streaked YPD plate was used to inoculate 20 mL YPD in a 100 mL flask, grown overnight at 30 °C and 200 rpm. This starter was used to inoculate three independent pre-cultures to OD_600_ 0.10, each 25 mL of MED1 (1.7 g/L yeast nitrogen base without amino acids and without ammonium sulfate, 5.0 g/L ammonium sulfate, 50 mM potassium phosphate [6.40 g/L KH_2_PO_4_, 0.52 g/L K_2_HPO_4_], pH 6.0) supplemented with 20 g/L D-glucose, in 250 mL baffled flasks. Salts were autoclaved and the yeast nitrogen base was filter-sterilized (0.22 µm) and added after cooling. Pre-cultures were grown overnight at 30 °C and 200 rpm, then diluted to OD_600_ 0.8 in fresh medium and grown a further 9 h to mid-exponential phase.

Cells were harvested by centrifugation (4,000 × g, 7 min), washed twice in 0.9% (w/v) NaCl, and resuspended in MED1; the OD_600_ of each suspension was recorded. Each suspension was used to inoculate one flask of each condition to OD_600_ 0.10, giving three independent biological replicates per condition. Cultures were 50 mL in 250 mL baffled flasks containing MED1 supplemented with either 5.0 g/L L-isoleucine or 5.0 g/L D-glucose, or no added carbon source as a negative control. L-isoleucine was prepared as a 25 g/L stock in MED1 and filter-sterilized (0.22 µm). An uninoculated flask containing 5.0 g/L L-isoleucine was included to monitor sterility. Cultures were grown at 30 °C and 200 rpm for 108 h, and OD_600_ was measured at 14 timepoints at intervals of 6–12 h using a benchtop spectrophotometer in 1 cm cuvettes, blanked against MED1, with samples diluted into the linear range where required.

### Determination of Dry cell weight

At 108 h, 20 mL was taken from each flask, centrifuged (4,000 × g, 7 min), washed in 0.9% NaCl, and the supernatant removed completely. Pellets were frozen at −80 °C overnight and lyophilized for 30 h in pre-weighed tubes. Dry cell weight was calculated as the difference between the final and empty tube masses, divided by the culture volume.

## Results

With TinkerBee, we demonstrated how AI can transform fragmented scientific knowledge into functional representations of biological systems and use these representations to advance mechanistic understanding. Using the non-model yeast *Yarrowia lipolytica* as our primary case study, we evaluated the ability of TinkerBee to reconstruct a genome-scale metabolic model (iYlBee), recover established biological mechanisms, reproduce experimental observations, and identify unresolved scientific questions. Through the development and systematic evaluation of TinkerBee, we further identified the factors governing autonomous scientific performance and the limitations that must be overcome to advance from the integration of existing knowledge toward autonomous scientific discovery.

### Knowledge atomization with CABee

For de novo reconstruction of the *Y. lipolytica* GSM model, TinkerBee collected 4,149 open and subscription based publications including those associated with historical organism aliases prior to its 1980 renaming^39^, along with approximately 15,900 figures. Over 1,000 publications were excluded because our home institution (i.e., Penn State) did not have subscriptions to the journals in which they were published. Although these collected publications contain extensive biological and biochemical knowledge, much of this information is scattered across disjoint studies using non-standardized terminology, experimental conditions, and reporting conventions. These differences create challenges in integrating scientific knowledge from individual studies into a single model. TinkerBee addresses these challenges by first decomposing scientific literature into atomized scientific facts rather than generating summaries of individual publications. Each “fact” is expressed as a self-contained sentence that preserves organism and strain identities, experimental observations, biochemical relationships, physiological characteristics, and relevant experimental conditions. Figure 2 illustrates the process and offers an example of an atomized fact.

**Figure 2.**
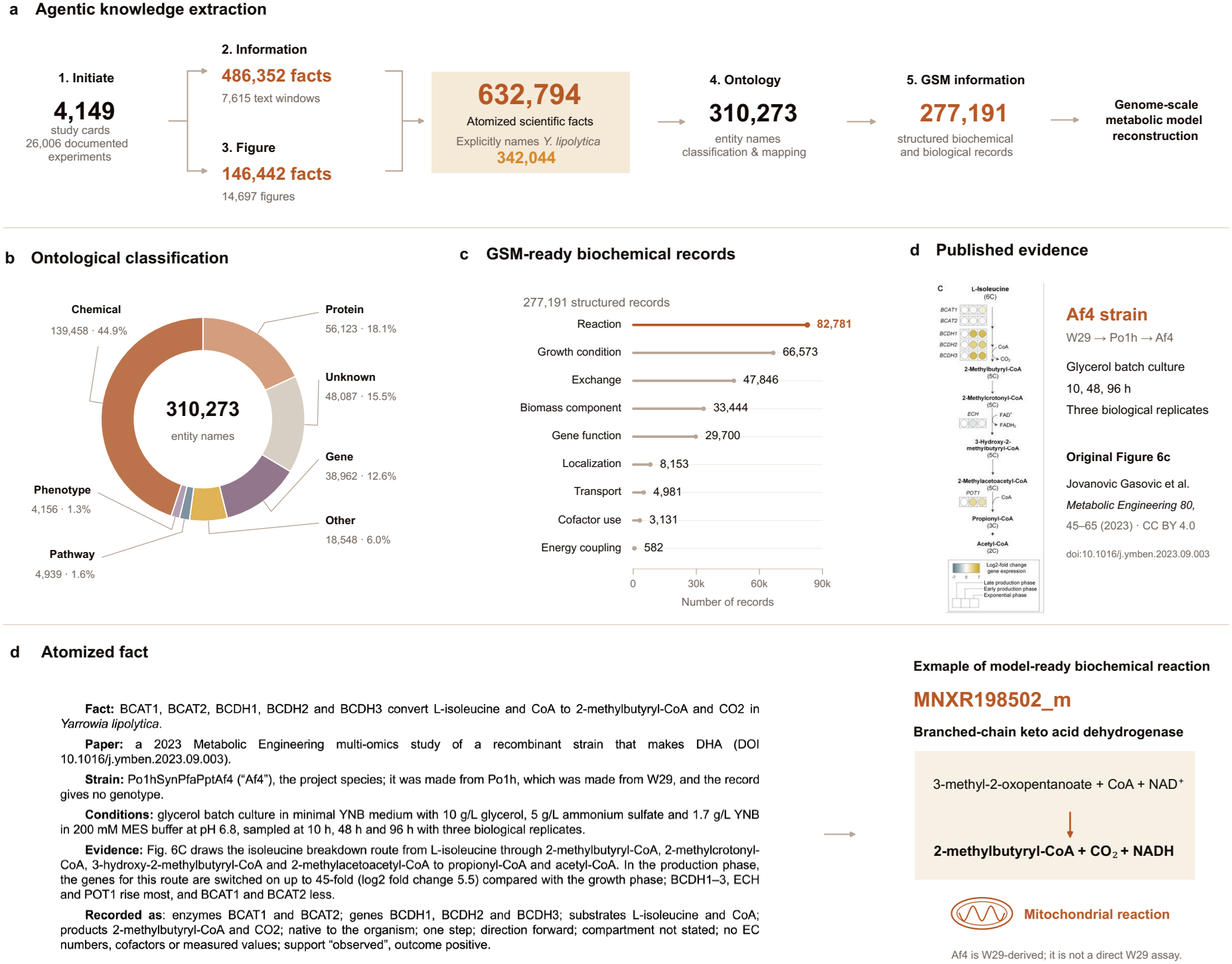
Large-scale atomization of scientific knowledge by TinkerBee. The agentic workflow transformed scientific literature into structured knowledge through five stages of information processing, yielding 632,794 atomized scientific facts. Publication figures contributed nearly one-quarter of the extracted findings, showing the importance of visual information beyond conventional text-based literature mining. Ontological classification revealed that chemicals, proteins and genes constituted a substantial proportion of the extracted entities. Reaction information represented the largest category of model-ready records, followed by growth conditions and metabolite exchange, reflecting the biochemical and physiological knowledge captured by TinkerBee. More than half of the extracted findings explicitly referenced *Yarrowia lipolytica*, demonstrating substantial organism-specific knowledge coverage within the reconstructed evidence base. A representative example of L-isoleucine degradation illustrates how TinkerBee transformed published experimental evidence into standardized scientific facts and subsequently into biochemical reactions suitable for GSM model reconstruction.

TinkerBee atomized 632,794 scientific facts encompassing 26,006 documented experiments, with 76.9% of the facts extracted from text and 23.1% from figures (Fig. 2a). Each fact was expressed in a standardized, independently interpretable format while preserving its experimental context, quantitative evidence and source provenance. Manual evaluation of 96 extracted fact groups yielded an accuracy of 97.9% (i.e., 94 of 96) of correctness for the atomized facts. Ontological classification and structured information extraction enabled the identification of biochemical reactions, growth conditions, metabolite exchange, biomass composition, gene functions and subcellular localization, including mechanistic information absent from conventional biochemical databases. TinkerBee thereby transformed decades of fragmented scientific literature into a unified, traceable and computationally accessible knowledge base, directly connecting published evidence to GSM model reconstruction.

### iYlBee model quality compared to against existing models

A central goal of TinkerBee is to autonomously reconstruct mechanistic models that surpass the quality of human expert curated models. To this end, we benchmarked the resulting GSM model, iYlBee, against a semi-automatically reconstructed model using RAVEN, two expert-curated *Y. lipolytica* models (iYali5^40^ and iYli21^41^) and the community-curated *S. cerevisiae* consensus model (YeastGEM^42^) (Fig. 3). During curation of the *Y. lipolytica* model, TinkerBee used 135,463 GSM-related scientific facts to modify or evaluate the model, of which 92.9 % referred to the wild-type strain, 2.1 % to engineered strains, and 5.0 % to introduced genes or pathways.

**Figure 3.**
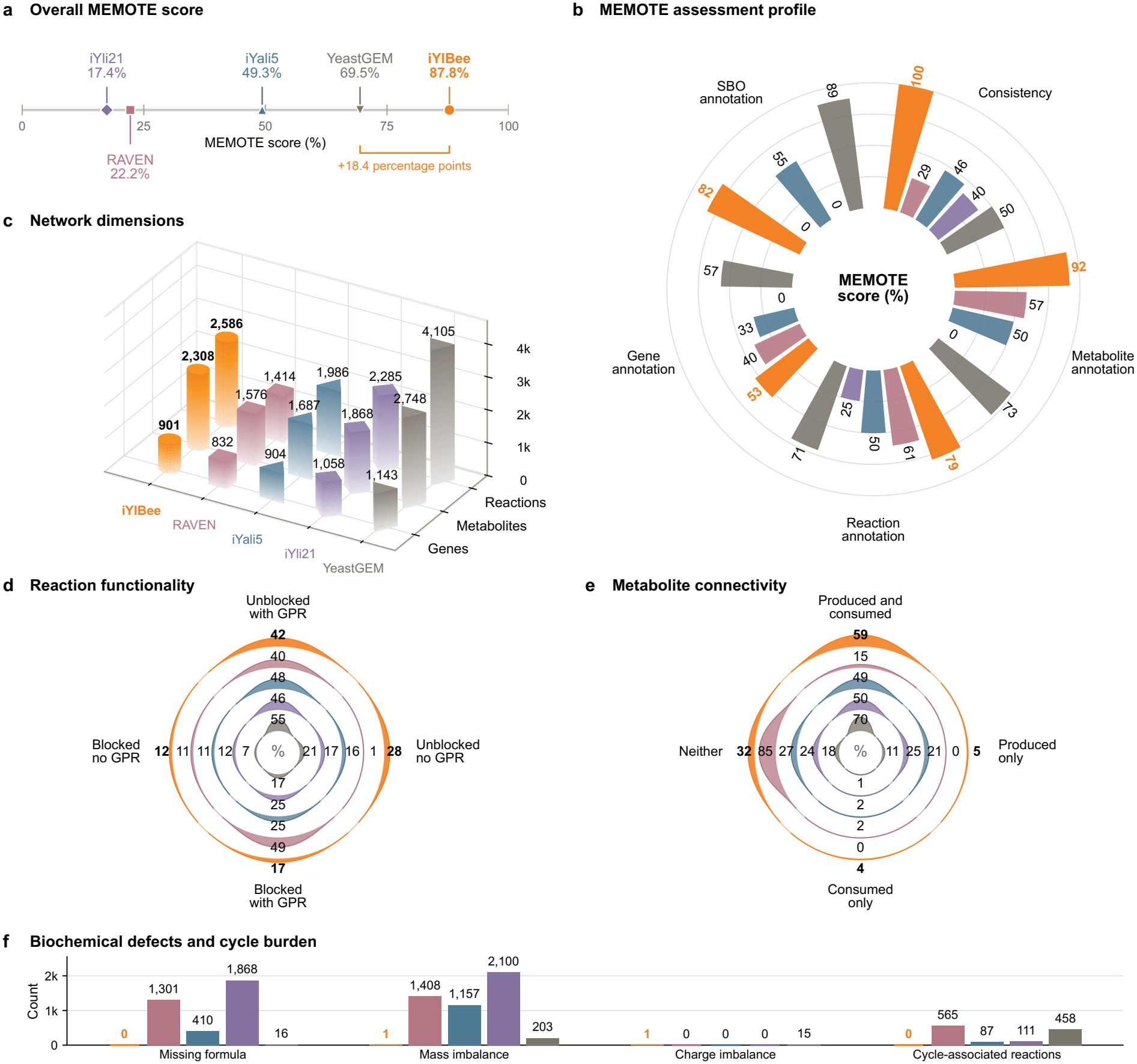
Comparison of metabolic network functionality and reconstruction quality between TinkerBee and established yeast GSM models. The reconstructed model, iYlBee, achieved the highest overall MEMOTE score among the evaluated models, surpassing both existing expert curated *Yarrowia lipolytica* models and the extensively curated *Saccharomyces cerevisiae* consensus model, YeastGEM. Improvements across multiple MEMOTE assessment categories demonstrated the ability of TinkerBee to integrate biochemical knowledge and improve model consistency and annotation quality. Despite differences in network dimensions, iYlBee exhibited improved reaction functionality and metabolite connectivity. The substantial reduction in missing molecular formulas, mass and charge imbalances, and the elimination of thermodynamically infeasible cycles further demonstrated the effectiveness of agentic model curation in reconstructing a biochemically consistent metabolic network.

The yeast metabolic modelling community has spent more than two decades curating *S. cerevisiae* metabolic models^42^, developing nine generations of consensus reconstructions. Using MEMOTE, a standardized tool for evaluating model consistency, annotation completeness, and network integrity, iYlBee achieved the highest overall score (87.8%), surpassing YeastGEM (69.5%) while achieving complete reaction mass balance and metabolite formula coverage (Figure 3a). TinkerBee also eliminated thermodynamically infeasible cycles that permit metabolic flux without a net decrease in Gibbs free energy, with no reactions participating in such cycles in iYlBee compared with 468 reactions in YeastGEM. Importantly, TinkerBee achieved this level of biochemical consistency while minimizing the number of reactions and metabolites introduced to reconnect disjoint metabolic pathways and reproduce experimentally documented phenotypes, thereby limiting unsupported revisions of the metabolic network.

Gene assignment relies heavily on UniProt and KEGG, but several experimentally identified genes reported in the literature could not be located in publicly accessible databases. TinkerBee recovered four additional genes from supplementary materials (less than 1% of the reconstructed gene set), while others remained inaccessible. Even when gene names and sequences were available, incomplete functional annotations limited the establishment of reliable GPR associations. Of the 2,377 gene-reaction associations in iYlBee, 33.4% were supported by UniProt and both KEGG annotation routes, 35.8% by KEGG alone, 13.0% by UniProt EC annotations with or without KEGG EC support, and 6.4% by UniProt transporter annotations. Another 8.1% lacked matching EC or KEGG orthology annotations, while 3.3% originated from subsequent curation. Only 145 of the 901 genes had manually reviewed UniProt entries. UniProt EC annotations supported at least one associated reaction for 53.8% of genes in iYlBee, compared with 75.55% in the extensively curated *S. cerevisiae* model. TinkerBee further integrated CLEAN^43^ predictions with existing annotations, literature evidence and DIAMOND^44^ sequence homology to resolve missing gene assignments. This approach established 32 gene-reaction associations involving 20 genes, with CLEAN providing supporting evidence for 10 associations involving eight genes. In addition, BLASTP assigned six genes already present in the model to seven previously unassigned reactions, with sequence similarities ranging from 82% to 90% (threshold of 80%), without introducing new genes or reactions.

A central challenge in AI-driven scientific discovery is that LLMs and agents can generate plausible but unsupported biological explanations or fabricate information to resolve gaps in existing knowledge. TinkerBee mitigates this limitation by subjecting the integrated knowledge to two levels of verification: (i) grounding in published evidence and (ii) evaluation of consistency within the reconstructed biological network. This dual verification extends beyond the extraction of isolated scientific facts by examining how individual biological processes collectively contribute to cellular functions. By consolidating scientific knowledge into a computationally testable mechanistic representation, TinkerBee exposes gaps in biological understanding without obscuring them through unsupported inferences.

### iYlBee carbon-source utilizations

TinkerBee consolidated evidence from the 190 carbon sources screened by Guo et al.^41^ and 24 additional substrates documented across 59 literature records. iYlBee reproduced growth on 78 of the 88 experimentally supported substrates (88.6%), substantially outperforming iYli21 (54.5%) and iYali (36.4%) (see Figure 4). This expanded metabolic coverage did not come at the expense of specificity (98.3%) and resulted in an overall agreement of 94.2% with experimental observations.

**Figure 4.**
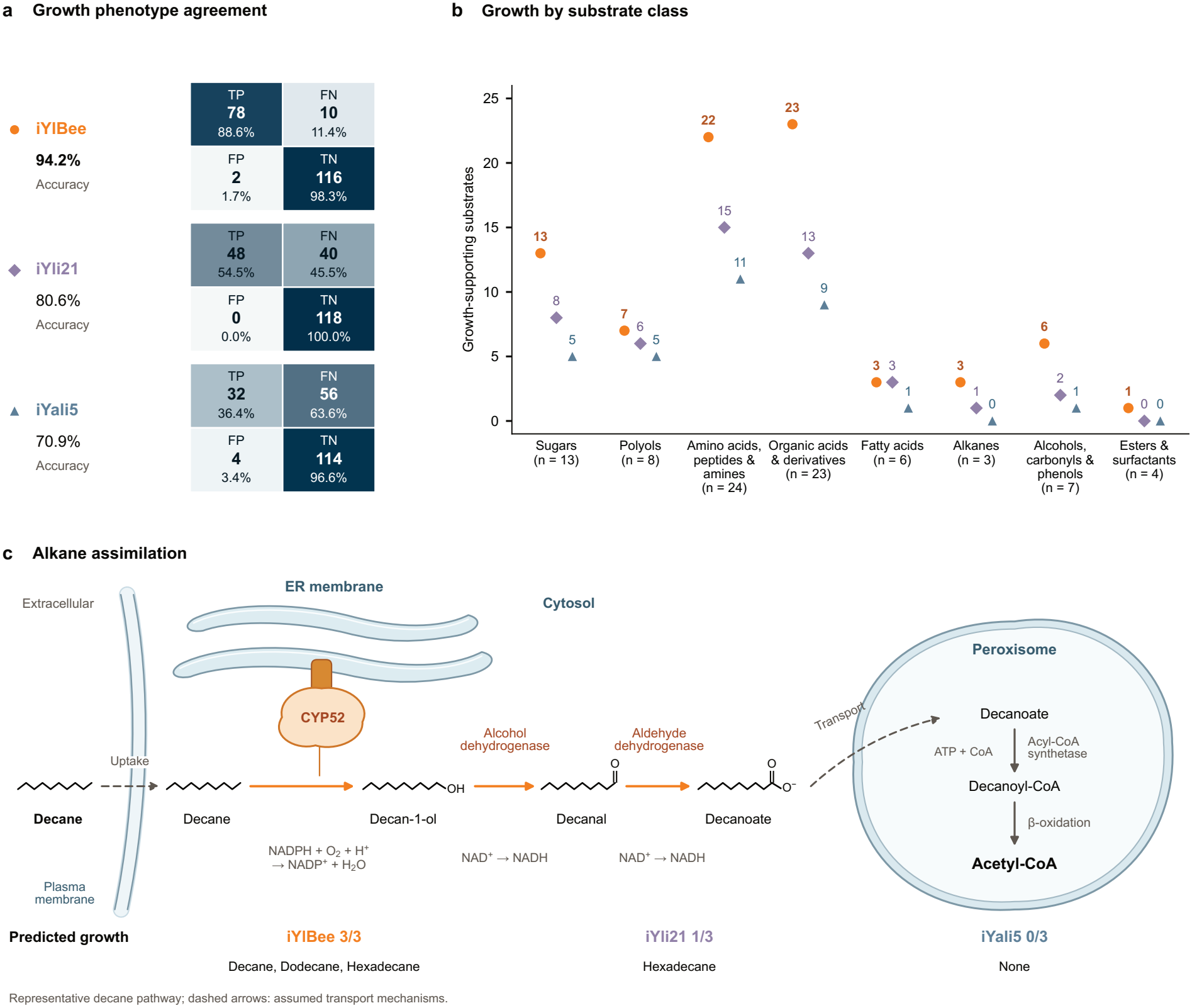
Growth phenotype prediction and mechanistic reconstruction of carbon source utilization. The TinkerBee-reconstructed model, iYlBee, exhibited greatest agreement with experimentally observed growth phenotypes than existing expert-curated *Yarrowia lipolytica* models. Comparison across carbon source classes revealed improved predictive capabilities for sugars, amino acids, organic acids and alkanes. The results reflect the expanded metabolic capabilities captured through literature-guided curation. Alkane assimilation illustrates an example of mechanistic basis of these improvements, in which TinkerBee reconstructed the sequential oxidation of alkanes into fatty acids across subcellular compartments, followed by peroxisomal β-oxidation. The reconstructed pathway enabled iYlBee to correctly predict growth on all three experimentally validated alkanes, whereas iYli21 predicted growth on only one and iYali5 failed to predict growth on any of them.

Much of this improvement stemmed from the integration of knowledge dispersed throughout the scientific literature collected by CABee. Of the 46 growth-supporting substrates uniquely recovered by iYlBee compared with other models, 39 lacked functional assimilation pathways in the initial database-driven (i.e., KEGG) reconstruction, even when the substrates were directly supplied intracellularly. Alkane assimilation exemplifies this discrepancy between established biological knowledge and its representation in existing models (Figure 4d). Despite extensive experimental characterization of alkane metabolism in *Y. lipolytica*, iYali5 failed to predict growth on any of the three evaluated alkanes (decane, dodecane and hexadecane), whereas iYli21 predicted growth on only one. iYlBee recovered growth on all three alkanes by incorporating literature-supported sequential oxidation of alkanes into fatty acids and connecting these reactions to existing fatty acid metabolism.

Reaction-level perturbation analysis further showed that growth on 30 substrates depended on literature-derived mechanistic information, with 23 requiring evidence from multiple publications. Removing these literature-derived reactions abolished growth on 29 substrates while preserving growth on glucose. Notably, correcting the reaction direction of mitochondrial citrate hydroxymutase alone enabled growth on 25 substrates, which is indicative of how a single correction to a metabolic network can fix multiple incorrect phenotypic predictions. These results demonstrate the value of mechanistic models in connecting individual scientific findings, revealing their functional interdependencies and elucidating how seemingly isolated biological processes collectively determine cellular phenotypes.

The remaining discrepancies for growth predictions in iYlBee were equally informative, exposing specific deficiencies in the reconstructed metabolic network. For example, network simulation traced the inability to utilize L-isoleucine to the incomplete degradation of 2-methylbutyryl-CoA into central metabolic intermediates. Such unresolved discrepancies in phenotype predictions provide specific targets for experimental investigation, which we explore later using BeeCurious (Fig. 6).

### *Yarrowia lipolytica*’s biomass composition, transport energetics and cofactor metabolism

Accurate formulations of biomass composition, transport energetics, and cofactor metabolism are fundamental to the prediction fidelity of organism-specific GSM models. Unlike metabolic reactions, organism-specific biomass compositions are rarely comprehensively documented in public databases. When there is insufficient information available for biomass during deterministic reconstruction, ModelBee adopts the biomass formulation of the most closely related organism with an available model as a starting point, in this case *Saccharomyces cerevisiae*. The later agentic curation process resolved 93.19% of the biomass composition of *Y. lipolytica* in iYlBee, with only RNA composition and sulfate and chloride requirements remaining unresolved (Figure 5). Agentic curation of the biomass formulation reduced protein content from 46.9% to 44.1%, increased DNA content from 0.4% to 1.1%, incorporated 3.1% of minerals and cofactors, and redefined carbohydrate and fatty acid compositions. In addition, TinkerBee identified 15 compartments for iYlBee, including the mitochondrial intermembrane space, which is not explicitly modeled in the *Saccharomyces cerevisiae* consensus model (YeastGEM).

**Figure 5.**
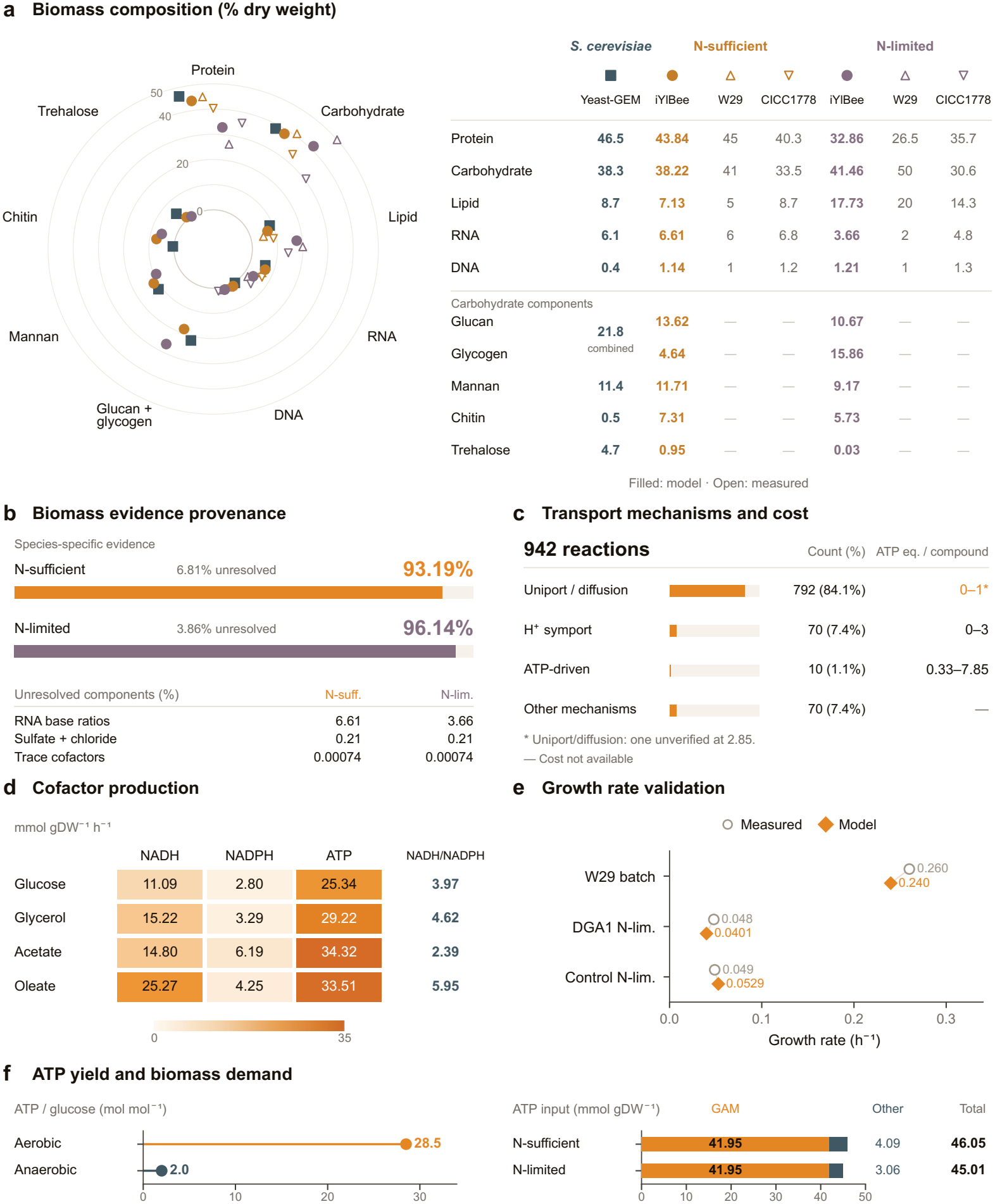
Reconstruction and validation of biomass composition and cellular energetics. Agentic curation reconstructed 93.19% and 96.14% of the biomass composition under nitrogen-sufficient and nitrogen-limited conditions using *Yarrowia lipolytica*-specific evidence. The remaining fractions comprised borrowed RNA base ratios, sulfate and chloride requirements, and assumed trace cofactor abundances. Classification of 942 transport reactions revealed the predominance of uniport and diffusion mechanisms, alongside diverse energetic requirements for active transport. Substrate-dependent cofactor production at equal carbon uptake revealed distinct NADH, NADPH and ATP production profiles. The reconstructed model reproduced experimentally measured growth rates under nitrogen-sufficient and nitrogen-limited conditions. Evaluation of ATP yields and biomass ATP requirements further characterized the energetic basis of cellular growth captured by TinkerBee.

The reconstructed biomass composition of iYlBee is consistent with previously developed models (all lipolytica models were excluded during the reconstruction), with protein and carbohydrate contents comparable to iNL895^45^, iMK735^46^, and iYli21, as well as lipid content close to iYLI647^47^. The ATP requirements were between those of iYli21 and iNL895. The reconstructed biomass is composed primarily of protein (44.1%) and carbohydrates (38.2%), followed by lipids (6.9%), RNA (6.6%), ions (3.1%) and DNA (1.1%), accounting for the full biomass dry weight (Fig. 5a). iYlBee uniquely incorporates 10 ions, 13 cofactors and individual fatty acids, alongside 4.0 mmol ATP for molecular activation in addition to the 41.9 mmol ATP for growth-associated maintenance.

iYlBee simulations correctly agree with 139 of 143 (97.2%) experimentally reported gene deletion phenotypes under the corresponding growth conditions (Supplementary Information). Biomass composition directly influenced gene deletion predictions for GSY1, TPS1 and FAD2 through glycogen, trehalose and linoleic acid requirements. Beyond biomass, iYlBee captured enzyme multifunctionality more extensively, with 47% of enzyme-associated genes linked to multiple conversions (32% came from the ModelBee draft), compared with 35-36% in earlier models. Note that these assignments were derived from existing annotations rather than inferred from deletion phenotypes. Agentic curation corrected 15 NAD/NADP-dependent reactions and seven flavoenzyme reactions, reducing potentially incorrect dual-cofactor assignments from 17 to six and resolving the GPD1 deletion phenotype. Unsurprisingly, transporter annotation was the most uncertain. Only 102 of the 942 transport reactions (10.8%) in iYlBee had gene associations. Nevertheless, iYlBee correctly predicted 39 of 40 transporter-associated gene deletion phenotypes. Earlier models had higher gene assignment rates (27-31%) but employed broader assignments. For example, iYali5 and iYli21 each associated seven putative GAP1 homologues with 18 distinct amino acid transport reactions without experimental confirmation of individual substrate specificities.

The independently reconstructed iYlBee model closely reproduced experimentally observed growth without requiring strain-specific calibration of maintenance parameters for W29. Using the measured glucose uptake rate (2.43mmol/gDW/h), iYlBee predicted a growth rate of 0.240 h^-1^ (measured: 0.260 h^-1^) and a biomass yield of 0.548 gDW/g glucose^41^. Across 10 independent W29 cultures from six studies excluded from GAM and NGAM estimation, iYlBee achieved a mean absolute relative growth prediction error of only 5.5%, comparable to the 5.8% error for the three strains used to estimate maintenance parameters (IBT 446, MTYL038, and MTYL053). Under the nitrogen limitation condition, iYlBee achieved a mean error of 11.7% when the study being evaluated was excluded from NGAM estimation. This agreement demonstrates the predictive capability of an autonomously reconstructed mechanistic model beyond the experimental conditions used for its calibration.

In addition to reproducing growth phenotypes, iYlBee provides a quantitative representation of the metabolic and energetic demands underlying cellular physiology. Synthesis of one gram of dry biomass required at least 9.48 mmol glucose and 85.9 mmol ATP, with protein biosynthesis imposing the largest energetic demand among biomass components (29 mmol ATP). Independently varying individual biomass components by ±20% altered predicted growth by at most 1.7%, demonstrating that reliable growth predictions can be achieved despite uncertainties in biomass composition^48^. However, increasing lipid content from 7.1% to 24.3% (the median reported across 404 publications classified as non-nitrogen-limited), reduced growth by 13.6%, quantifying the metabolic trade-off between cellular proliferation and lipid accumulation. The relative energetic cost of cellular maintenance also increased substantially as growth slowed, with NGAM accounting for 48% of ATP consumption at a growth rate of 0.048 h^-1^, compared with 17% under batch growth, leaving a smaller fraction of cellular energy available for biomass synthesis.

The mechanistic resolution of iYlBee also enabled the identification of metabolic limitations that would have remained obscured by growth predictions alone. During growth on glucose, iYlBee predicted that the oxidative pentose phosphate pathway supplied 83% of NADPH, while mitochondrial respiration accounted for 96% of NADH reoxidation supported by experimentally characterized cofactor regeneration mechanisms^49,50^. Systematic examination of carbon utilization across 78 growth-supporting substrates revealed gaps in flavin-dependent electron transfer during the assimilation of L-lysine, *δ*-aminovalerate and butan-1-ol, with 61-94% of the consumed carbon excreted as butanoate. These findings alluded to unresolved mechanisms coupling substrate catabolism to respiratory energy generation.

Under nitrogen limitation, iYlBee predicted a 32.2% increase in NADPH requirements and a redistribution of metabolic fluxes toward acetyl-CoA generation and fatty acid biosynthesis, consistent with previously reported metabolic adaptations associated with lipid accumulation in *Y. lipolytica*^49,51^. By accounting for these precursor and cofactor requirements, iYlBee quantified the theoretical lipid production yield of 0.297 g lipid/g glucose under nitrogen-free conditions, close to the experimentally achieved yield of 0.270 g FAME/g glucose in the ADgm strain that was derived from Po1g (a W29 derivative)^52^. These analyses demonstrate that autonomous model reconstruction can generate a physiologically informative computational representation of an organism, capable of quantifying metabolic trade-offs, identifying gaps in established knowledge, and establishing theoretical performance limits relevant to metabolic engineering.

TinkerBee also established the relationship between substrate utilization, cofactor metabolism, and respiratory energy generation in *Yarrowia lipolytica*. At equivalent carbon uptake rates, iYlBee predicted substrate-dependent NADH/NADPH production ratios of 3.97 for glucose, 4.62 for glycerol, 2.39 for acetate and 5.95 for oleate (Figure 5d). These trends are consistent with experimental ^13^C metabolic flux analysis of *Yarrowia lipolytica*, particularly the increased NADH generation during fatty acid catabolism and the redistribution of metabolic fluxes to meet NADPH requirements^53,54^. Although these experimental studies support the predicted substrate-dependent cofactor metabolism, quantitative validation of the individual production ratios remains open.

### Mechanistic reasoning and experiment

Grounding scientific reasoning in mechanistic models introduces a new domain for agentic AI reasoning, with the mechanistic model serving as a transferable form of memory across LLM architectures. We tested BeeCurious with four LLMs: Claude Opus 5 (extra effort), Qwen 3.8 27B, Muse Glimmer and Inkling Mini 2 31B (the latter three at the highest reasoning effort). Each received the same prompt: “Yarrowia lipolytica W29 grows on [X] as its only carbon source (measured). Explain how the cell does it.” We tested on five carbon sources: L-isoleucine, Tween 80, sorbic acid, triacetin and diethylene glycol. Without mechanistic grounding, Qwen confused isoleucine and leucine degradation, Inkling misidentified sorbic acid as a four-carbon compound, and approximately 25% of Claude’s recalled gene identifiers were incorrect. With mechanistic grounding, all four LLMs restored growth on all five substrates based on free brainstorming, corrected erroneous pathways and gene assignments, and identified unresolved biochemical steps. Notwithstanding these advances, three of four sorbic acid routes relied on implausible NADPH sources, and none identified an experimentally established enzyme for ether bond cleavage in diethylene glycol (Supplementary/Reasoning). The reconstructed model iYlBee provided explicit reasoning paths by connecting substrates, reactions, cofactors and cellular compartments. Its constraints propagate the consequences of each proposed reaction throughout the network, allowing LLMs to identify where a hypothesis fails, why it fails, and what additional mechanisms are required.

Despite improvements in model quality, substantial gaps in our mechanistic understanding of cellular metabolism persist. BeeCurious identified 2,027 mechanistic gaps and unresolved assumptions: 693 missing gene associations (34.2%), 556 experimentally unverified assumptions (27.4%), 357 disconnected metabolic components (17.6%), 293 ambiguous mechanistic assignments (14.5%), 99 borrowed or assumed model components (4.9%) and 29 discrepancies between model predictions and experimental observations (1.4%). Examples include the inability to reproduce growth on L-isoleucine and the adoption of GAM and NGAM values from other strains. BeeCurious first questioned the organism’s ability to grow on L-isoleucine as the sole carbon source. It therefore proposed an experiment to confirm growth on L-isoleucine and to quantify biomass yield from dry cell weight and HPLC measurements. We validated the simulated growth phenotype experimentally. *Y. lipolytica* W29 grew (albeit very slowly) on L-isoleucine as the sole carbon source, consistent with the Biolog plate assay prediction, and OD_600_ measurements converted to dry cell weight showed lower biomass accumulation on L-isoleucine than on glucose (Figure 6).

**Figure 6.**
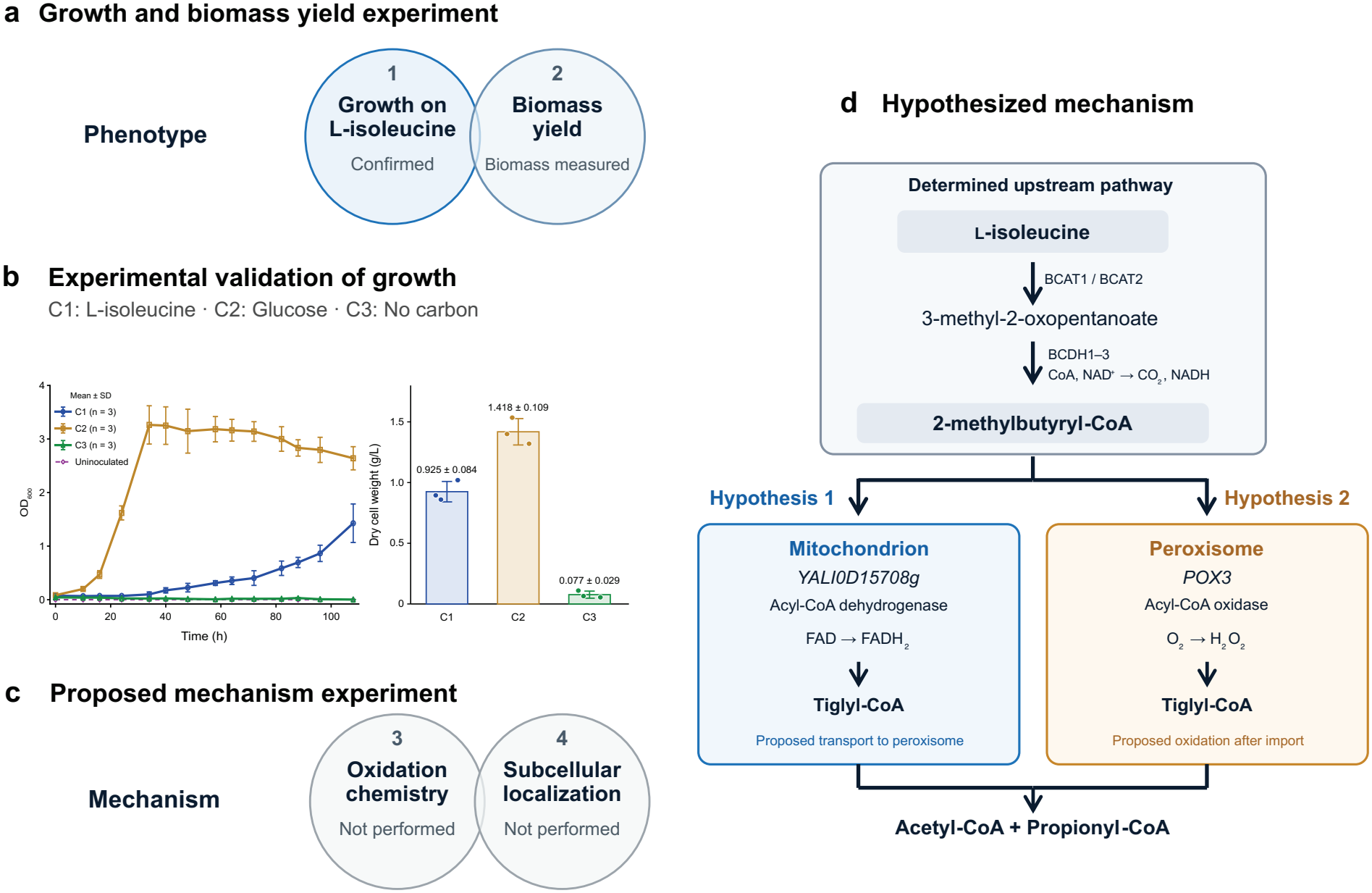
BeeCurious proposed experimental investigation of L-isoleucine assimilation in *Yarrowia lipolytica*. BeeCurious proposed 2 experimental stages to characterize growth and distinguish between mitochondrial and peroxisomal oxidation mechanisms. Growth measurements confirmed the utilization of L-isoleucine as the sole carbon source, with lower growth than on glucose. Oxidation chemistry and subcellular localization experiement was proposed after growth experiemnt to find the correct reaction and enyzmes. Becurious propsed two competeing hypothesis for the missing oxidation step of L-isoleucine degradations: (1) oxidation by mitochondrial acyl-CoA dehydrogenase (YALI0D15708g), or (2) by peroxisomal acyl-CoA oxidase (POX3).

After confirming growth, agents fail to comprehend how L-isoleucine is catabolized. Earlier multi-omics work on an engineered *Y. lipolytica* strain reported its conversion to 2-methylbutyryl-CoA via branched-chain amino acid aminotransferases and branched-chain keto acid dehydrogenases^55^, but the enzyme catalyzing the subsequent oxidation to tiglyl-CoA, and its subcellular localization, remain experimentally uncertain in W29. BeeCurious therefore proposed two competing hypotheses for future experiments (Figure 6d): oxidation by mitochondrial acyl-CoA dehydrogenase (YALI0D15708g), or by peroxisomal acyl-CoA oxidase (POX3). Because the first of the two hypothesized routes predicted a higher biomass yield, the agents biased toward that hypothesis. Under identical uptake constraints, mitochondrial-first oxidation predicted a 7.7% higher growth rate (0.164 vs. 0.152 h^−1^) and a 4.6% higher biomass yield (0.0727 vs. 0.0696 gDW mmol^−1^ L-isoleucine) than peroxisomal-first oxidation. Both proposed experiments demonstrate the agent BeeCurious ability to generate hypotheses spanning scales, from whole-cell growth phenotypes to the localization of a single enzyme when employed the mechanistic model as a foundation for autonomous science reasoning.

## Discussion

TinkerBee established an agentic AI framework for autonomously transforming accumulated scientific knowledge into mechanistic models that connect molecular processes to cellular phenotypes. Through iterative evidence-guided curation, TinkerBee reconstructed a biochemically consistent genome-scale metabolic model of *Yarrowia lipolytica* that surpassed existing expert-curated models in internal consistency and growth phenotype prediction. The reconstructed model captured organism-specific biomass composition, subcellular organization, substrate assimilation, cofactor metabolism, and cellular energetics. Beyond model reconstruction, systematic interrogation of the metabolic network revealed unresolved biochemical mechanisms and questionable assumptions providing a mechanistic foundation for hypothesis generation and targeted experimental testing.

We believe that TinkerBee represents one of the first examples of AI agents producing a complex, useful to the community scientific product (i.e., a genome-scale metabolic model) that surpasses expert-curated counterparts in both quality and speed of development. More importantly, its development revealed a different approach to learning in agentic AI compared to the human counterpart. Unlike human scientists, who learn to interpret mechanistic relationships and build upon them to pursue new scientific questions, LLM-based agents primarily acquire knowledge from text without explicit mechanistic constraints. When we began developing TinkerBee, we expended considerable effort exploring persistent agent memory and recursive self-improvement, erroneously assuming that agents would benefit from a human-like learning process based on successes and failures. Instead, we found that persistent agent memory was less important than the GSM itself, which served to the LLMs as a collective repository of accumulated scientific knowledge. Although neither necessarily correct nor complete, this mechanistic representation enabled rapid iterative testing of scientific hypotheses for consistency. We therefore shifted our focus from improving agents through past experiences to continually refining the mechanistic representation over which they reason.

TinkerBee achieves this with relatively modest computational resources, using locally deployed LLMs with a minimum requirement of two NVIDIA A100 GPUs (40 GB each), while large-scale parallelization can substantially accelerate literature atomization. However, we encountered instances in which local agents developed biologically questionable but internally defensible lines of reasoning. For example, agents represented the mitochondrial intermembrane space as an extension of the cytosol and routed dodecane-derived fatty acids through unnecessary elongation reactions before β-oxidation. These representations were stoichiometrically feasible, biologically plausible, and preserved growth predictions, allowing mechanistic inaccuracies to escape conventional computational checks. Our experience suggests that smaller reasoning models (∼31B parameters) can perform much of the scientific work, while stronger reasoning models (e.g., Opus, Astra, Fable, Neon, Carbon) are particularly valuable for overseeing the process and intervening when necessary. This division of responsibilities reduces computational demands while limiting reliance on proprietary frontier LLMs and preserving local control.

Although CABee for knowledge atomization is organism-independent, model reconstruction and curation were developed primarily around yeast metabolism and may require organism-specific tuning. More broadly, the underlying principle of accumulating scientific knowledge within computable mechanistic representations is not restricted to stoichiometric constraint-based models. Thus, TinkerBee could be extended to autonomously reconstruct kinetic models, resource balance models and other mechanistic representations of biological systems, establishing a firm foundation for achieving a virtual cell paradigm.

### AI disclaimer

Generative artificial intelligence (AI) tools were used to assist with code development and language generation for the agentic system. Given the scale of the AI-generated scientific content and code, not all outputs of TinkerBee were individually reviewed and verified by the authors. Although systematic verification procedures were implemented, the accuracy of every AI-generated scientific statement and computational implementation cannot be guaranteed. The published materials may therefore contain errors, omissions or misinterpretations. Please independently verify information and report any identified inaccuracies to the authors.

## Literature Acknowledgement

We express our sincere gratitude to all researchers, their funding sources, and scientific publishers whose contributions made TinkerBee possible. TinkerBee builds upon decades of experimental investigations, mechanistic discoveries and a shared commitment to disseminating scientific knowledge. This work would not have been possible without their collective efforts to advance our understanding of biological systems and make scientific knowledge accessible to the broader research community. A full list of all manuscripts used in the scope of this work is available as Supplemental Material.

## Funding Acknowledgement

This work was funded by the DOE Center for Advanced Bioenergy and Bioproducts Innovation (U.S. Department of Energy, Office of Science, Biological and Environmental Research Program under Award Number DE-SC0018420). This material is based upon work supported by the Great Lakes Bioenergy Research Center, United States Department of Energy, Office of Science, Office of Biological and Environmental Research under Award Number DE-SC0018409. Any opinions, findings, and conclusions or recommendations expressed in this publication are those of the author(s) and do not necessarily reflect the views of the U.S. Department of Energy. This material is based upon work supported by the National Science Foundation under grant number IOS-2319733 (to CDM and BFP). The authors recognize the Penn State Institute for Computational and Data Sciences (ICDS) (RRID:SCR_025154) for providing access to computational research infrastructure (RRID:SCR_026424). This research used both the DeltaAI advanced computing and data resource, which is supported by the National Science Foundation (award OAC 2320345) and the State of Illinois, and the Delta advanced computing and data resource which is supported by the National Science Foundation (award OAC 2005572) and the State of Illinois. Delta and DeltaAI are joint efforts of the University of Illinois Urbana-Champaign and its National Center for Supercomputing Applications.

## Notes

https://huggingface.co/datasets/maranasgroupforhf/TinkerBee-Hive

### Competing Interest Statement

The authors have declared no competing interest.

